# A single episode of *F. nucleatum* bacteremia generates colorectal tumor colonization and increases tumor growth

**DOI:** 10.64898/2026.12.10.773155

**Authors:** Anya McDaniel, Stuart Phipps, Nghi Dang, Regina Irwin, Camila González-Arancibia, Mackenzie Sweatt, Huong Tran, Goo Lee, Rachael Guenter, Andrea Gillis, Karin M. Hardiman, Angela M. Carter

## Abstract

The second leading cause of cancer-related death in the United States and worldwide, is colorectal cancer (CRC). While the overall incidence of CRC is declining, the incidence in populations younger than 50 years of age is rising. Younger individuals are currently also being diagnosed with more advanced stages of disease. These observations indicate a potential shift in environmental factors that promote tumorigenesis or tumor progression. Of note, the opportunistic pathogen *F. nucleatum* is associated with tumor recurrence and worse overall outcomes in CRC patients. In murine models of CRC, intratumoral injection of *F. nucleatum* promotes tumor progression. Interestingly, in addition to CRC and other gastrointestinal proximal cancers, *F. nucleatum* has been detected in tumors from breast, cervical, prostate, and ovarian cancer patients, indicating a potential hematogenous route of *F. nucleatum* inoculation. In support of this possibility, intravenous injection of *F. nucleatum* into tumor-bearing mice results in acute tumor colonization. In the current study, we show that a single delivery of *F. nucleatum* into the blood of multiple mouse models leads to extended tumor colonization. This colonization is associated with increased tumor growth rates in a CRC mouse model but not in a glioblastoma model, indicating potential differences in *F. nucleatum* regulation of tumor-intrinsic signaling pathways. This work highlights a potential role for tumor microbiome-modulating factors in the current rise in early-onset CRC and supports development of *F. nucleatum*-targeted therapies for augmentation of current cancer treatment approaches.

## Introduction

Colorectal cancer (CRC) is currently the second-leading cause of cancer-related death across all age groups^1-3^ and the leading cause of cancer-related death in adults under age 50^4,5^. Overall incidence of CRC has steadily declined over the past three decades, however, rates in younger groups are rising^5-7^. In addition, early-onset CRC patients are being diagnosed with advanced stage tumors at higher rates than older counterparts^6^. These observations have prompted investigation into nongenetic drivers of disease. Lifestyle factors, such as diet and alcohol intake, and comorbidities, such as obesity, have all been implicated in early-onset CRC^8,9^. In addition to these elements, recent evidence indicates that alterations in microbiome composition may play a role as well^10^.

While shifts in oral and gut microbiome compositions are associated with many cancer types^11,12^, bacteria also directly colonize solid tumor microenvironments^13,14^. For colorectal cancer patients, the presence of *Fusobacterium nucleatum* (*F. nucleatum*) within primary tumors is associated with tumor recurrence and decreased survival^15,16^. Further, *F. nucleatum* is enriched within metastatic tissues compared to both normal surrounding tissues and primary tumors^17^. Together, this indicates that *F. nucleatum* may be playing a role in CRC progression.

*F. nucleatum* is a gram-negative, anaerobic member of the human oral microbiome^18^. It is an opportunistic pathogen that is amenable to laboratory culture, making investigations that inform causality and mechanisms of disease regulation feasible in cancer models. Intratumoral injection into human CRC xenografts demonstrates enhancement of tumor growth while intratumoral injection into syngeneic CRC models trends toward an increase^19,20^. Regulation of both tumor cell signaling and immune states is implicated in the effects of *F. nucleatum* on cancer pathophysiology^21^.

The primary niche for *F. nucleatum* is the oral cavity; however, these bacteria survive the acidic environment of the stomach and can be detected in the lower gastrointestinal (GI) tract^22^. As such, primary tumor colonization may occur at the GI/tumor interface. However, *F. nucleatum* has been detected in breast^23^, cervical^24^, prostate^25^ and ovarian tumors^26^, as well as umbilical cord blood and placenta from women experiencing pregnancy complications^27^, suggesting hematogenous routes of colonization also exist. In support of this possibility, intravenous (I.V.) injection of *F. nucleatum* into syngeneic mouse CRC tumor models demonstrates tumor localization at 1-3 days post-injection^28^. In fact, direct comparison of *F. nucleatum* administration via oral gavage versus I.V. injection demonstrates efficient colonization of most tumor models following I.V. administration, but rare colonization following gavage^28^. However, whether the amount of accumulation that occurs after injection of *F. nucleatum* into the blood supports long-term colonization that is sufficient to impact CRC tumor phenotypes is not known. Here, we present evidence that *F. nucleatum* from the blood effectively localizes to CRC tumors within 24 hours, that colonization is sustained for at least nine days, and that tumor growth is increased under these conditions.

## Results

### Intravenously administered *F. nucleatum* localizes to subcutaneous CT26-RLuc CRC mouse tumors

We first tested multiple doses of *F. nucleatum* for localization to CT26-RLuc syngeneic CRC mouse tumors following a single intravenous injection of bacteria. To do this, we generated a subcutaneous model and monitored tumor formation and volume by IVIS imaging and caliper measurement (Fig. 1A-B). Once tumors were ∼400 mm^3^, we administered vehicle alone (PBS), 1 × 10^7^ CFU *F. nucleatum*, or 2 × 10^8^ CFU *F. nucleatum* by retro-orbital (R.O.) injection. Tumors were harvested at 24 hours post-injection and assessed for relative abundance of *F. nucleatum*. This analysis demonstrated dose-dependent *F. nucleatum* localization to CRC tumors by 24 hours following one episode of transient bacteremia (Fig 1C).

**Figure 1.**
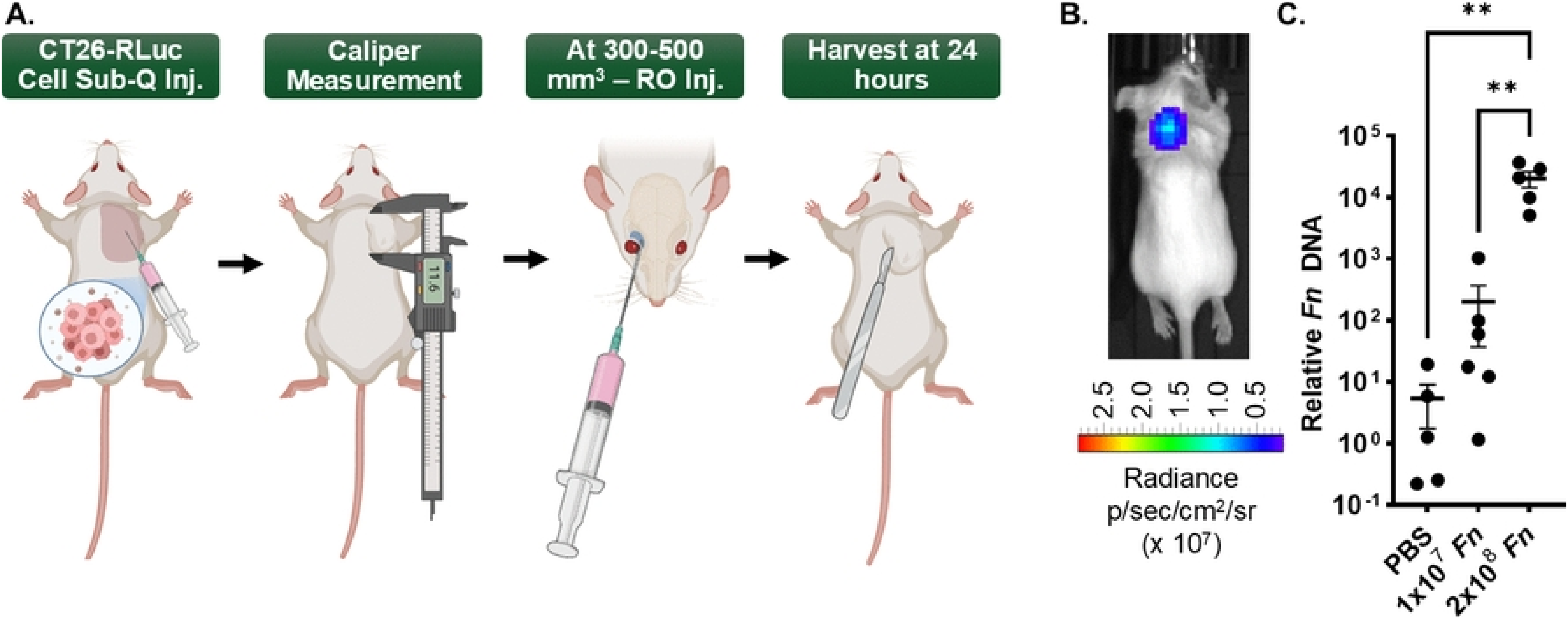
Intravenously administered *F. nucleatum* (*Fn*) localizes to subcutaneous CT26-RLuc CRC tumors. A. Schematic of experimental design. CT26-RLuc cells were injected subcutaneously into Balb/c mice. Tumor formation was monitored by luminescence imaging (IVIS). Upon tumor detection, vehicle (PBS) or *Fn* (at CFU indicated) was administered by R.O. injection. Animals were euthanized and tumors resected 24 hours post-R.O. injection. B. Representative luminescence image (IVIS) of CT26-RLuc subcutaneous CRC tumor model mice. C. qPCR analysis (*Fn fomA*/mouse *gapdh*) of DNA extracted from subcutaneous tumors harvested at 24 hours post-R.O. injection (n = 5-6). One-way ANOVA with Tukey’s multiple comparisons test.

### The ability of blood-borne *F. nucleatum* to localize to subcutaneous tumors, and form stable colonies, is not CRC specific

To determine whether the observed localization of *F. nucleatum* was CRC specific or a general feature shared across tumor types, we next generated a subcutaneous pancreatic ductal adenocarcinoma (PDAC) model using syngeneic KPC mouse cells. Upon tumor detection, we administered either vehicle alone (PBS) or 5 × 10^7^ CFU *F. nucleatum* to both male and female KPC tumor model mice by R.O. injection. Animals receiving *F. nucleatum* were split into two groups, and tumors were harvested at either 24 hours or 96 hours post-injection. Comparison of the relative abundance of *F. nucleatum* between groups revealed localization to PDAC tumors by 24 hours and a further increase in levels at 96 hours, suggesting that bacteria localizing to tumors established proliferative colonies (Fig. 2). No sex dependent trends were observed.

**Figure 2.**
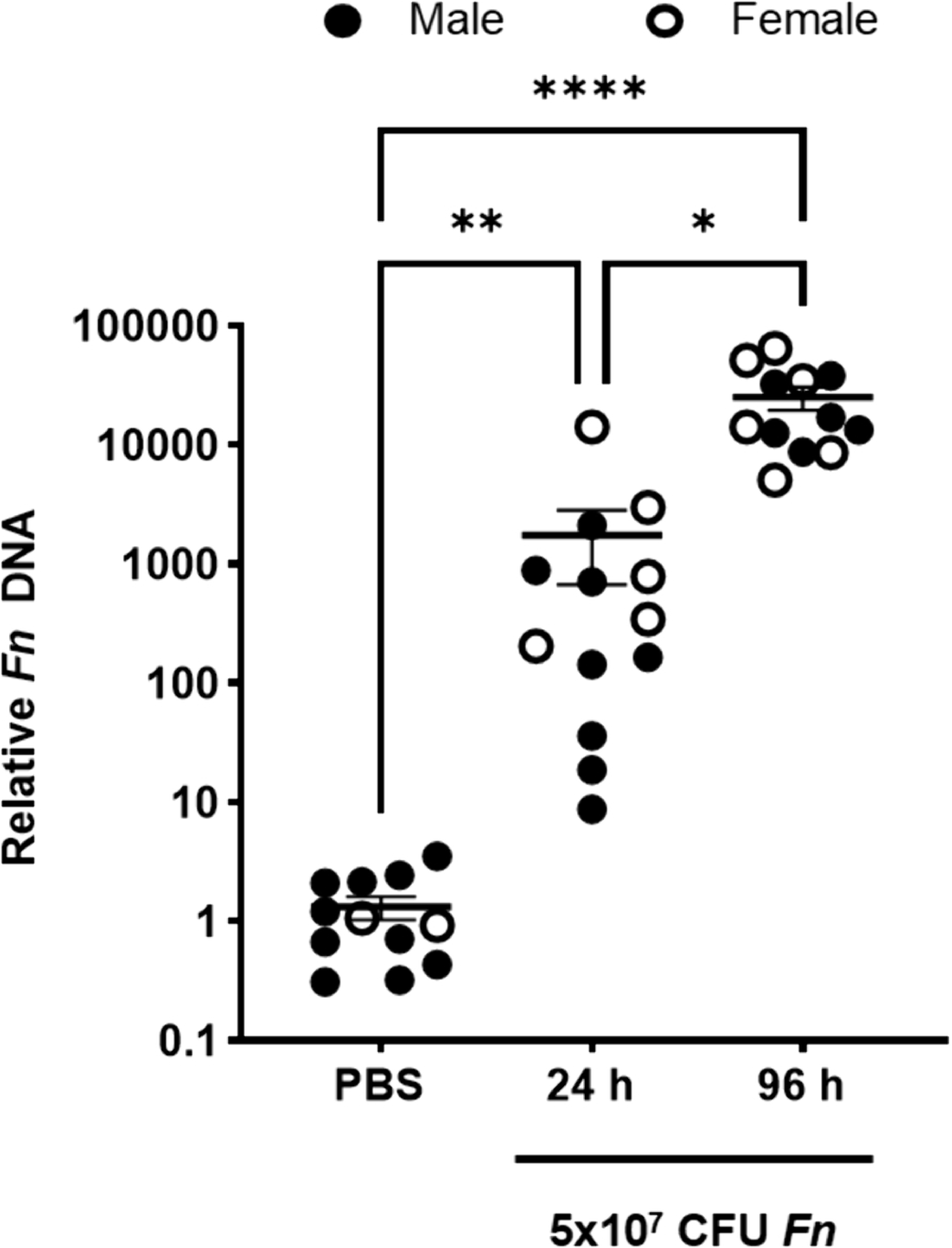
Blood-borne *F. nucleatum* (*Fn*) colonizes subcutaneous PDAC tumors in both male and female mice. qPCR analysis (*Fn fomA*/mouse *gapdh*) of DNA extracted from tumors of subcutaneous KPC model mice (male and female) collected 1-day post-R.O. injection of PBS or 1 and 4 days post-R.O. injection of *Fn*. Data normalized to the average of Tumor-PBS samples (n = 12-13).

### Intravenously administered *F. nucleatum* colonizes orthotopic CT26-RLuc CRC tumors but not healthy organs

We next tested the ability of *F. nucleatum* to specifically colonize orthotopic CRC tumors. To do this, we injected CT26-RLuc CRC cells into the rectal mucosa of Balb/C mice and monitored tumor formation by IVIS imaging (Fig. 3A-B). Following detection of successful tumor formation, we administered vehicle alone (PBS), 1 × 10^7^ CFU *F. nucleatum*, or 5 × 10^7^ CFU *F. nucleatum* by R.O. injection. Mice were then monitored by MRI (3 sessions over 8 days) and euthanized for organ and tumor collection 9 days post-R.O. injection. We then compared the relative abundance of *F. nucleatum* in healthy organs and tumor tissue. We found no presence of *F. nucleatum* in the brain, heart, kidney, liver, lung, pancreas, or spleen (Fig. 3C). However, 80% of animals that received injection of *F. nucleatum* exhibited detectable levels of the bacteria in tumor tissues (Fig. 3C). Tumor colonization was confirmed by H&E staining and IHC for *F. nucleatum* in sections of fixed tumors (Fig. 3D-E). Colonies of *F. nucleatum* were found primarily within necrotic regions of the tumor (Fig. 3D-E), consistent with typical patterns for anaerobic bacterial colonization.

**Figure 3.**
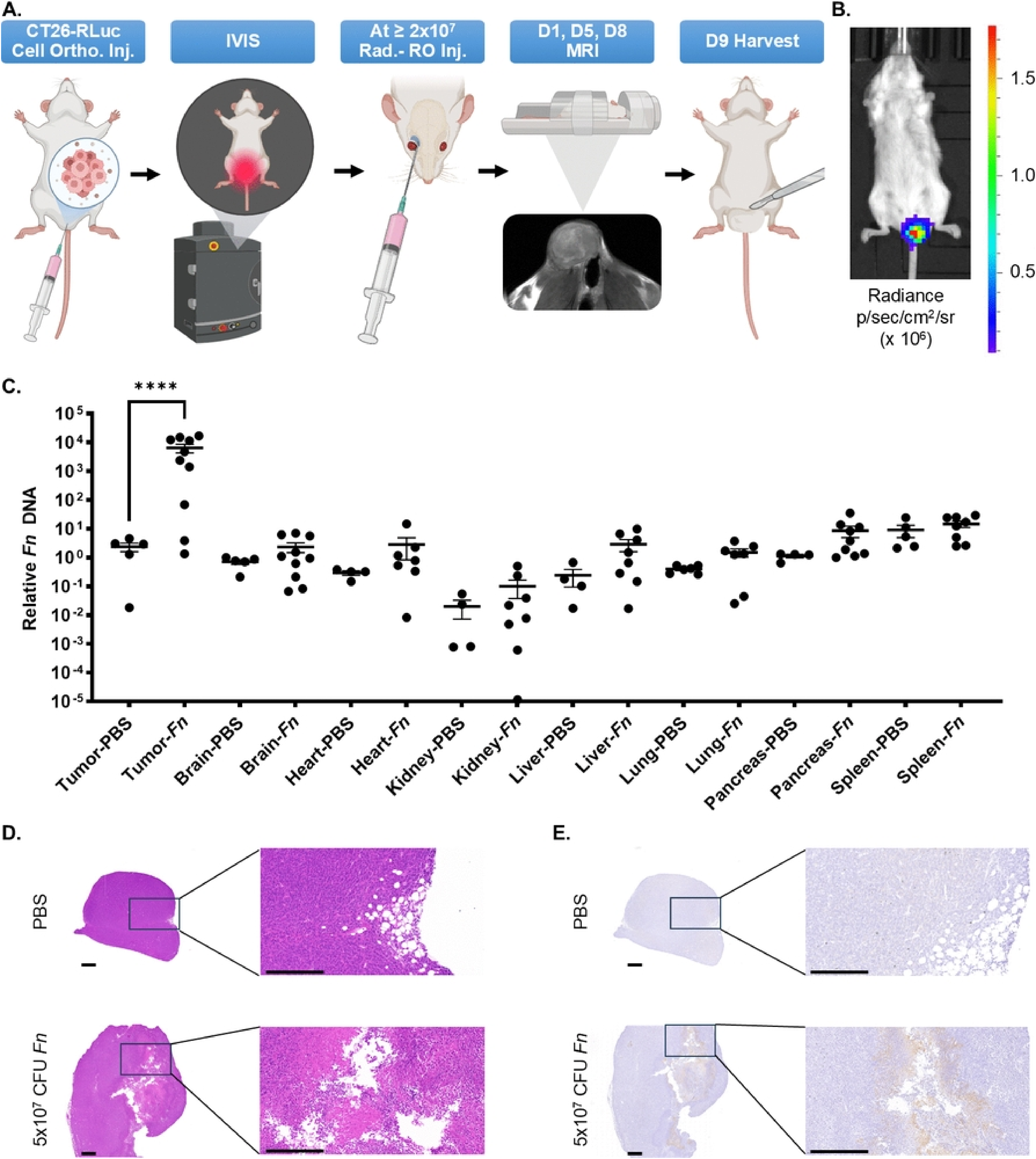
Intravenously administered *F. nucleatum* (*Fn*) specifically colonizes orthotopic CT26-RLuc CRC tumors. **A**. Schematic of experimental design. CT26-RLuc cells were injected into the distal rectal mucosa of Balb/c mice. Tumor formation was monitored by luminescence imaging (IVIS). Upon tumor detection, vehicle (PBS) or *Fn* (5 × 10^7^ CFU suspended in PBS) was administered by R.O. injection. MRI was performed 1, 5, and 8 days (D1, D5, and D8) post-R.O. injection. Tumors and normal organs were harvested on Day 9 (D9). **B**. Representative luminescence image (IVIS) of CT26-RLuc orthotopic CRC tumor model mice. **C**. qPCR analysis (*Fn fomA*/mouse *gapdh*) of DNA extracted from tissues of orthotopic tumor model mice collected 9 days post-R.O. injection of PBS (n = 4-5) or *Fn* (n = 7-10). Data normalized to the average of Tumor-PBS samples. **D-E**. Representative images of H&E stain (D) and IHC for *Fn* (E) in sections of Carnoy-fixed paraffin-embedded orthotopic tumors harvested at 9 days post-R.O. injection with PBS or *Fn*. Scale bars = 500 μm.

### Blood-borne *F. nucleatum* increases CRC tumor growth

After confirming colonization of orthotopic CRC tumors by *F. nucleatum*, we investigated the impact of *F. nucleatum* administration on tumor growth within the same cohort of mice. To do this, we analyzed MRIs obtained on days 1, 5, and 8 (Fig. 4A) following R.O. injection of vehicle alone (PBS), 1 × 10^7^ CFU *F. nucleatum*, or 5 × 10^7^ CFU *F. nucleatum*. Animals receiving 5 × 10^7^ CFU *F. nucleatum* exhibited a 10-fold increase in tumor volume over 8 days while animals receiving vehicle exhibited 5-fold tumor growth (Fig. 4B) during the same period. For animals receiving 1 × 10^7^ CFU *F. nucleatum*, 80% displayed growth patterns identical to vehicle-treated animals (black data points, Fig. 4C) and 20% exhibited growth patterns greater than 2 standard deviations above the average for the control group, similar to growth observed in 5 × 10^7^ CFU *F. nucleatum* treated animals (red data points, Fig. 4C). There were no differences in day 1 tumor volumes between groups, eliminating variance in tumor growth phase at experimental onset (i.e. vehicle or *F. nucleatum* injection) as a potential driver of observed differences (Fig. 4D).

**Figure 4.**
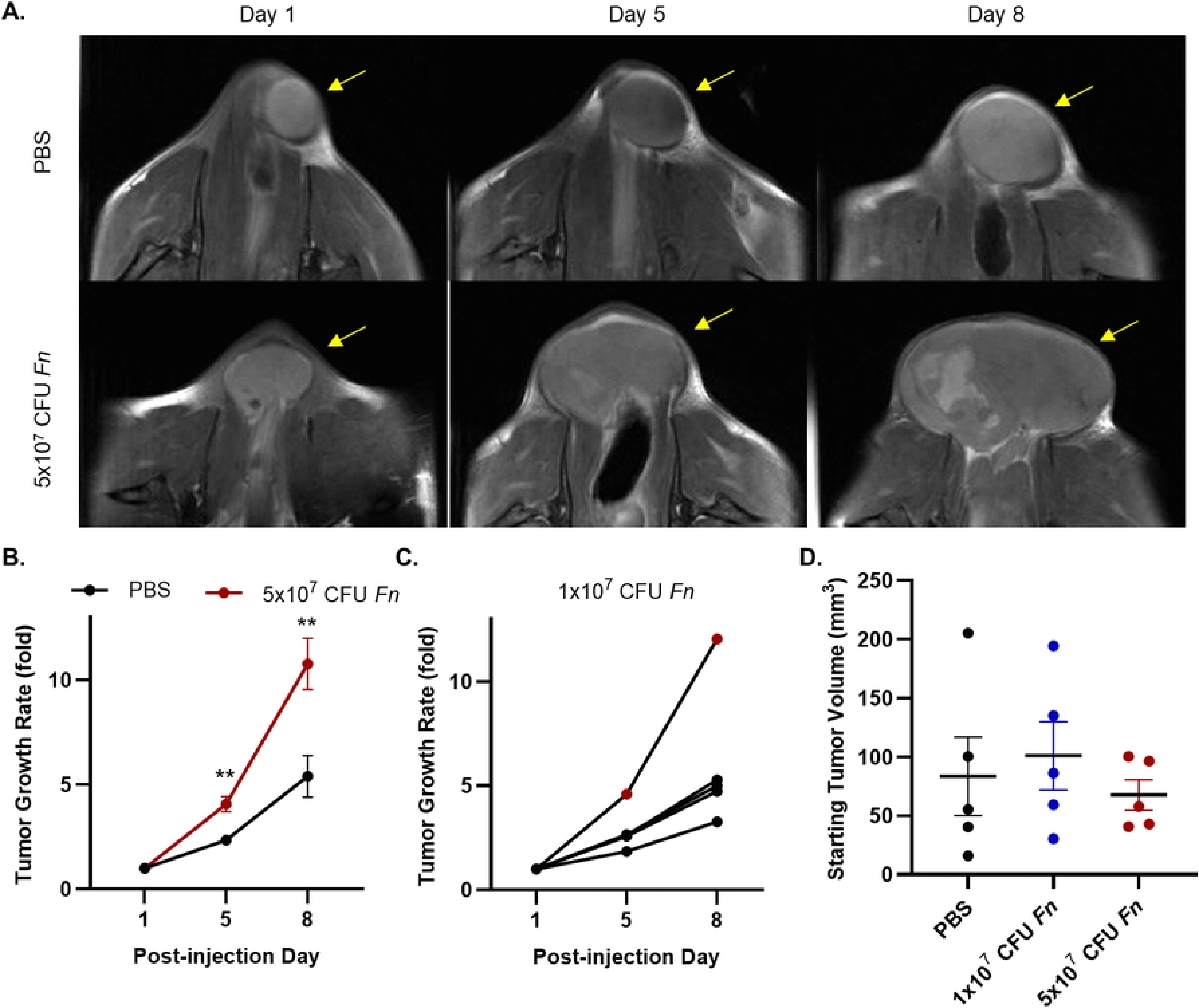
Blood-borne *F. nucleatum* (*Fn*) increases orthotopic CRC tumor growth. **A**. Representative MRIs over time. **B**. Average quantification of tumor growth rates in mice administered PBS or 5 × 10^7^ CFU *Fn* (n = 5). Normalized to day 1 volume (fold) **C**. Quantification of tumor growth rates in individual mice receiving 1 × 10^7^ CFU *Fn*. Black data points indicate growth similar to control animals in (B) and red data points indicate growth > 2 SD above control group. **D**. Tumor volume on post-injection day 1 for individual mice. Two-way ANOVA (B) and one-way ANOVA (D), Tukey’s multiple comparisons test, error bars represent SEM.

### Blood-borne *F. nucleatum* colonizes subcutaneous GBM tumors without altering tumor growth

To further examine the CRC-specificity of *F. nucleatum* colonization and impact on tumor growth, we investigated a human U87 glioblastoma subcutaneous xenograft model (Fig. 5A-B). U87 cells were injected into Nu/Nu mice and tumor size was monitored once every two days by manual caliper measurement. Once tumors reached 200-300 mm^3^, animals were divided into two groups to receive vehicle alone (PBS) or 5 × 10^7^ CFU *F. nucleatum* by R.O. injection. Successful colonization of U87 tumors by *F. nucleatum* was observed in 73% of tumors (Fig. 5C). However, there were no effects on tumor growth rates over a 10-day period (Fig. 5D). Tumor colonization was confirmed by H&E staining and IHC for *F. nucleatum* in sections of fixed tumors (Fig. 5E-F). Consistent with observations in the orthotopic CRC model (Fig. 3D-E), *F. nucleatum* colonized necrotic regions of GBM tumors.

**Figure 5.**
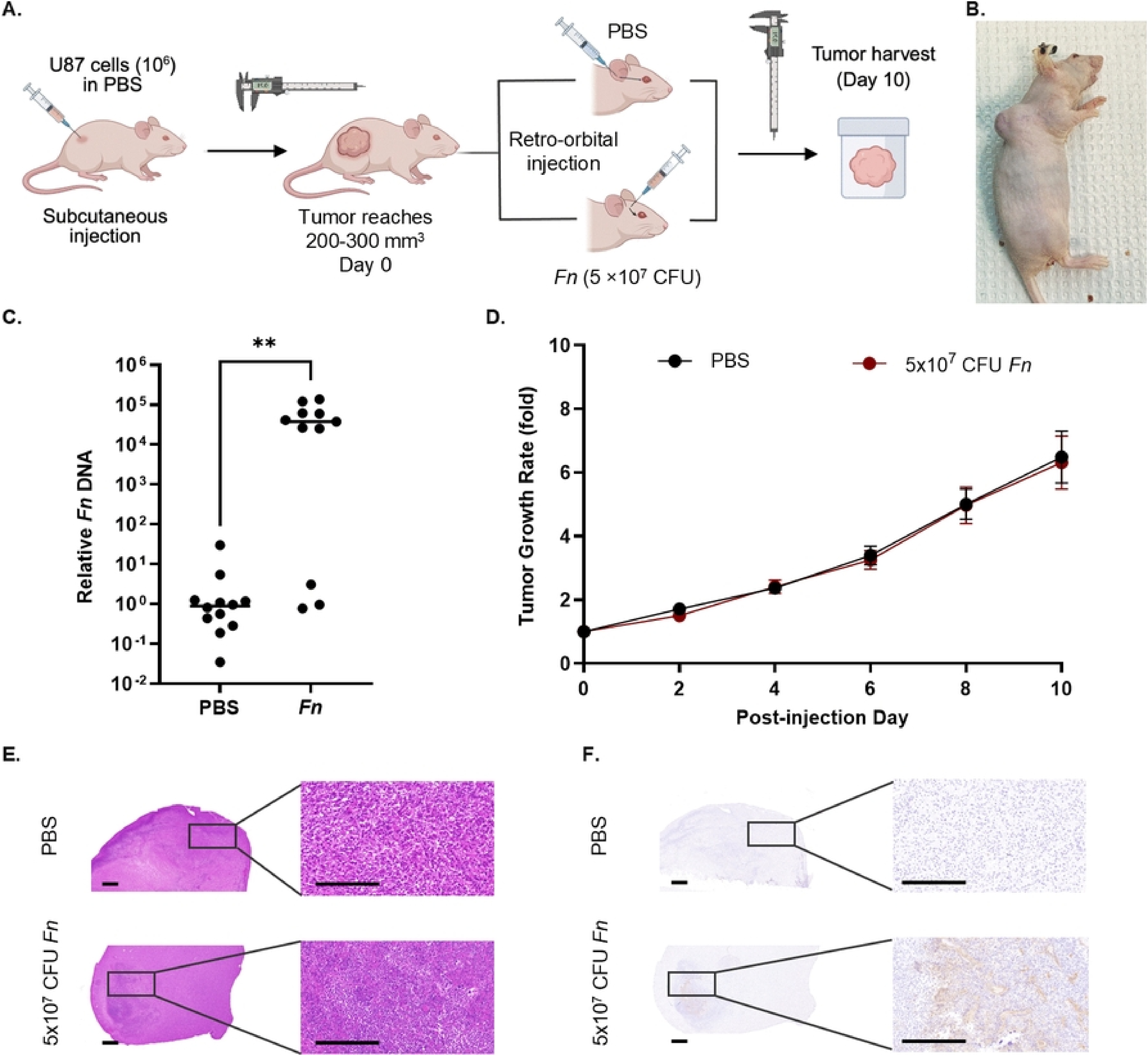
Blood-borne *F. nucleatum* colonizes subcutaneous GBM tumors without altering tumor growth. **A**. Schematic of experimental design. Human U87 cells were injected subcutaneously into Nu/Nu mice. Tumor volume was monitored by measurement with calipers. Once tumor size reached 200-300 mm^3^, vehicle (PBS) or *Fn* (5 × 10^7^ CFU suspended in PBS) was administered by R.O. injection. Caliper measurements continued for 10 days and then tumors were harvested. **B**. Representative image of subcutaneous GBM model mice. **C**. qPCR analysis (*Fn fomA*/mouse *gapdh*) of DNA extracted from tumor tissue collected 10 days post-R.O. injection. Data normalized to the average of Tumor-PBS samples. **D**. Fold change in tumor volume over time in mice administered PBS or *Fn*, calculated from serial caliper measurements and normalized to volume on R.O. injection day (Day 0). **E-F**. Representative images of H&E stain (E) and IHC for *Fn* (F) in sections of Carnoy-fixed paraffin-embedded U87 tumors harvested at 10 days post-R.O. injection with PBS or *Fn*. Scale bars = 500μm.

## Discussion

*F. nucleatum* was consistently detected in all tumor models investigated in this study, including two different syngeneic tumor models (CT26 and KPC), both immunocompetent and immunocompromised models (in Balb/c, C57BL/6, and Nu/Nu mice), both subcutaneous and orthotopic tumor models (CT26), and a human xenograft model (U87) as well as across three distinct tumor cell types (CRC, PDAC, and GBM) following R.O. injection into the blood. This is consistent with *F. nucleatum* detection in several tumor types from human patients^21,29^. These findings support results from a prior study demonstrating *F. nucleatum* colonization of syngeneic colorectal tumor models (CT26 and MC38) 3 days after intravenous injection^28^.

The bimodal effect on tumor growth upon treatment of orthotopic CRC mice with 1 × 10^7^ CFU *F. nucleatum* indicates there is a critical threshold for the number of tumor-resident *F. nucleatum* required to impact tumor growth. This possibility is supported by prior observations that mutant *F. nucleatum* strains that do not localize to CRC tumors following I.V. injection, do not increase tumor volumes at experimental endpoints while injection of wild-type *F. nucleatum* exhibits a robust impact^19,28^. As a caveat, the CT26 orthotopic CRC model used reaches humane endpoints in less than 2 weeks following detection of tumor formation. For 80% of animals, an initial dose of 1 × 10^7^ CFU *F. nucleatum* may not have reached the critical mass required within the tumor to impact growth over the 8-day period we utilized for testing. In human patients, the disease time course is extended, providing ample time for initial localizing bacteria to generate large, bio-active colonies.

*F. nucleatum* colonized both orthotopic syngeneic CRC tumors and subcutaneous GBM xenografts; however, increased growth was only observed in the syngeneic CRC model. It is possible that microenvironment, rather than tumor cell type, is the driver of this phenotype. Indeed, I.V. injection of *F. nucleatum* into Balb/c breast cancer-bearing mice leads to increased tumor volume after 8 days, but injection into SCID breast cancer-bearing mice does not^23^. This indicates *F. nucleatum*-mediated immunosuppression in the ability of *F. nucleatum* to enhance tumor growth. Of note, intratumoral injection of *F. nucleatum* into immunocompromised subcutaneous xenograft models of both CRC and GBM does increase tumor growth rates^19,30^. This suggests that intrinsic biological differences between tumor cell types interface uniquely with immune modulation and minimal effective doses of *F. nucleatum*. These findings further support the concept that the effect of *F. nucleatum* on tumor pathophysiology is multifaceted involving both immune and tumor cell modulation.

This study indicates that factors that enhance *F. nucleatum* localization from blood and successful colonization of CRC tumors may result in rapid disease progression. Of note, in addition to the increase in incidence of CRC in individuals younger than 50 years of age, the tumors present in this population are diagnosed at advanced stages of disease^6^. Although speculative, it is possible that environmental factors that enhance the ability of *F. nucleatum* to localize to CRC tumors or enhance *F. nucleatum* survival within the tumor environment may be at play. Enhanced colonization of early lesions could drive rapid disease progression, leading to presentation of advanced stage tumors.

## MATERIALS AND METHODS

### Animal studies

This study was carried out in strict accordance with the recommendations by the School of Medicine’s Division of Animal Care, which is staffed with several veterinarians. The University of Alabama at Birmingham is AAALAC accredited and operates under the principles outlined in the Guide for the Care and Use of Laboratory Animals. All animal research performed is described in an animal protocol approved by the UAB Institutional Animal Care and Use Committee (IACUC). All lab personnel have been trained by veterinary staff, or other qualified lab members, in laboratory animal care and handling and the specific procedures necessary for completion of this proposal. The protocol was approved by the UAB IACUC (Protocol Number: 23139). All animals were euthanized by CO2 asphyxiation followed by cervical dislocation or decapitation. These methods are consistent with the recommendations of the American Veterinary Medical Association (AVMA) Guidelines on Euthanasia.

### *F. nucleatum* cultures

*Fusobacterium nucleatum* subsp. *nucleatum* (*Fn;* ATCC No. 23726) was cultured in liquid tryptic soy broth (TSB; Millipore) supplemented with 1% Bacto Proteose Peptone No. 3 (Gibco) and 0.05% L-cysteine hydrochloride (Sigma-Aldrich). Passage 1 cultures were inoculated at 1:100 and incubated statically under anaerobic conditions at 37°C for 48 hours prior to administration to animals.

### Cancer cell culture

CT26-RLuc cells were cultured in RPMI 1640 supplemented with 10% fetal bovine serum (FBS). U87 cells were cultured in DMEM supplemented with 10% FBS. KPC cells were cultured in DMEM/F12 (1:1) with 10% FBS and 1% Penicillin and Streptomycin. All cells were maintained in a humidified incubator at 37°C under 5% CO_2_.

### Cancer mouse models

#### Subcutaneous models

All cancer cells were resuspended in sterile phosphate-buffered saline (PBS) prior to injection. Tumor dimensions were monitored using digital calipers. Tumor volumes were estimated using the formula volume = 0.5*(minimum dimension^2^)*(maximum dimension). For CRC models, 5 × 10^5^ CT26-RLuc cells, suspended in 100 μl, were injected subcutaneously into the upper right flank of 5-7 week old female BALB/c mice (Jackson Labs). Once tumors reached 250-600 mm^3^ animals were divided into three groups, by distributing matching tumor volumes between all groups, to receive retro-orbital injections of vehicle (sterile PBS), 1 × 10^7^ CFU *F. nucleatum*, or 2 × 10^8^ CFU *F. nucleatum*. After 24 hours, animals were euthanized with CO_2_ followed by cervical dislocation or decapitation. Tumors were extracted and processed for analyses. For GBM models, 1 × 10^6^ U87 cells, suspended in 100 μl, were injected subcutaneously into the upper right flank of 6-week old male NU/NU mice (Crl:NU-Foxn1nu from Charles River). Once tumors reached 200-300 mm3 animals were divided into two groups to receive retro-orbital injections of vehicle (sterile PBS) or 5 × 10^7^ CFU *F. nucleatum*. Tumor dimensions were monitored every 2 days for 10 days. Animals were euthanized, as performed with CRC models, and tumors were extracted and processed for analyses. For PDAC models, 5 × 10^5^ KPC cells, suspended in 100 μl, were injected subcutaneously into the upper right flank of 1.5-4 month old male and female C57BL/6 mice bred in house. Once tumors were >100 mm^3^ animals were divided into three groups, by distributing matching tumor volumes between all groups, to receive retro-orbital injections of vehicle (sterile PBS, 1 group), or 5 × 10^7^ CFU *F. nucleatum* (2 groups). After 24 hours, the group receiving PBS and one group receiving *F. nucleatum* were euthanized, as performed with CRC models, and tumors extracted and processed for analyses. Tumors from the second group receiving *F. nucleatum* were extracted 96 hours post-injection.

#### Orthotopic models

CT26-RLuc cells were resuspended in 50% Matrigel in PBS prior to injection into 6-week old female Balb/c mice (Jackson Labs). Mice were anesthetized with 2% isoflurane. Sterile forceps were used to gently dilate the anal sphincter and 5 × 10^4^ CT26-RLuc cells were injected into the distal posterior rectal mucosa approximately 1-2 mm above the anal verge. Animals were monitored by IVIS to detect successful tumor formation, defined as ≥ 2 × 10^7^ radiance units, then divided into three groups, by distributing matching radiance values between all groups, to receive retro-orbital injections of vehicle (sterile PBS), 1 × 10^7^ CFU *F. nucleatum*, or 5 × 10^7^ CFU *F. nucleatum*. Mice were then monitored by MRI twice a week for 1.5 weeks.

### IVIS

Mice were injected intraperitoneally with 2.5 mg of D-luciferin (GoldBio). Mice were then anesthetized with 2% isoflurane and imaged for bioluminescence 10 mins post-injection using Living image software and an IVIS Lumina III (PerkinElmer) available through the Small Animal Imaging Facility of the O’Neal Comprehensive Cancer Center.

### MRI

Mice were anesthetized with 2% isoflurane and placed on MRI-compatible physiological monitoring system (SA Instruments Inc., Stony Brook, NY). MRI was performed with a Bruker Biospec 9.4 Tesla instrument using Paravision 5.1 software (Bruker Biospin, Billerica, MA). A Bruker 72mm ID volume coil was used for excitation and a custom 24mm surface coil for signal reception (Doty Scientific Inc., Columbia, SC). Animals were imaged in supine position on a Bruker animal bed system with circulating heated water to maintain body temperature. A 2D T2-weighted RARE sequence was used for imaging of the abdomen. The following imaging parameters were used: TR/TE= 2000/25 ms, echo spacing=12.5 ms, ETL = 4, 2 averages, 29 contiguous axial slices with 1mm thickness, FOV =30 × 30mm and matrix =300 × 300 for an in-plane resolution of 100 μm.

Tumor volumes were quantitated using ImageJ Fiji software.

### *In vivo F. nucleatum* administration

Bacteria were pelleted by centrifugation, supernatant was removed by aspiration, and cells were resuspended in anoxic sterile PBS. Mice were anesthetized with 2% isoflurane followed by administration of one drop of 0.5% proparacaine hydrochloride ophthalmic solution directly into the eye. After 1 minute, mice received a single retro-orbital injection of either vehicle (sterile PBS) or *F. nucleatum* (CFU indicated in figures). Male and female mice received 100 μl and 75 μl total volume, respectively.

### Tumor DNA Extraction

At harvest, a section of tumor was frozen for biochemical analysis. For DNA extraction, tumor tissue was crushed while frozen and then suspended in BashingBead Buffer for extraction using the Quick-DNA Fecal/Soil Microbe Miniprep Kit (Zymo Research, Cat. No. D6010) according to the manufacturer’s protocol.

### Quantitative Real-Time PCR (qPCR)

PCR was performed using FomA primers specific for *F. nucleatum* (Forward - AGTTGCTCCAGCTTGGAGACCAAAT, Reverse - AAGTTTACTTTTGTTAAAGTTTGTAATCTTCC) and GAPDH primers specific for mouse (Forward – CTCCCACTCTTCCACCTTCG, Reverse – GCCTCTCTTGCTCAGTGTCC) or human (Forward: 5’- ACCTGCCAAATATGATGAC-3’, Reverse: 5’-ACCTGGTGCTCAGTGTAG-3’) genes. Each reaction contained 100 ng DNA. Samples were analyzed using three technical replicates for each biological replicate. Cycling conditions were 95°C for 10 minutes, followed by 40 cycles of 95°C for 15 seconds and 60°C for 1 minute. Samples were then held at 95°C for 1 minute and 60°C for 1 minute before melt-curve analysis.

### Staining and immunohistochemistry

At harvest, a section of tumor was fixed in Carnoy’s solution for 24 hours then transferred to 80% ethanol for storage until being embedded with paraffin. Blocks were sectioned (5 µm) and processed for hematoxylin & eosin staining or IHC analysis. For IHC, slides were deparaffinized in xylene twice for 5 minutes and rehydrated in 100% ethanol twice for 3 minutes, 95% ethanol for 3 minutes, and 75% ethanol for 3 minutes, followed by a DI water wash. Slides were treated with 0.3% hydrogen peroxide in PBS for 15 minutes at room temperature, followed by three PBS washes. Slides were then blocked with 3% normal goat serum in 0.3% Triton X-100 in PBS for 1 hour at room temperature. *F. nucleatum* specific antibody (Antibodies-online) was used at a 1:300 dilution in 3% normal goat serum plus 0.3% Tween 20 in PBS and incubated overnight at 4°C. Slides were then washed with PBS and incubated with goat anti-rabbit IgG (H+L), biotin-conjugated secondary antibody (Pierce, Cat. No. 31820; 1:500) in 3% normal goat serum plus 0.3% Tween 20 in PBS for 1 hour at room temperature. Slides were incubated with HRP streptavidin (Vector Laboratories, SA-5704) for 30 minutes at room temperature. DAB (Sigma-Aldrich, D7304) was applied for 3 minutes. Slides were then counterstained with hematoxylin (Sigma-Aldrich, 51275) for approximately 5 seconds, followed by a 15-minute wash in tap water. Slides were dehydrated in 100% ethanol, cleared in xylene, and coverslips applied using Permount® mounting medium. Slides were imaged on a 3DHISTECH Pannoramic MIDI digital scanner.

## Acknowledgements

These studies were supported by an Alpha Omega Alpha Carolyn L. Kuckein Student Research Fellowship and a Short Term Research Experiences Medical Students Fellowship (UAB Surgery Department T35DK116670) to A.C.M.; an NIH R01DA056484, an NIH R21DA059844, the UAB Office of Research through a Comprehensive Neuroscience Pilot Award and a Center for Addiction and Pain Prevention and Intervention Pilot Award, and an O’Neal Comprehensive Cancer Center Catalyst Award to A.M.C.; and an O’Neal Comprehensive Cancer Center Shared Resources Voucher to A.M.C. and K.M.H; an S10 OD028498 to UAB’s Preclinical Imaging Shared Facility; and a P30CA013148 to the O’Neal Comprehensive Cancer Center.

## Author contributions

A.M.C., K.M.H, and A.G. contributed to project conception and supervised the work. A.M.C., K.M.H, A.G., R.G., A.C.M, R.I., and N.T. designed experiments. A.M.C., K.M.H, A.C.M., R.G., S.P., N.D., R.I., M.S., C.G.A., and H.T. conducted the work. A.M.C, A.C.M., R.I., and N.D analyzed data. A.M.C. interpreted the data. A.M.C. and A.C.M wrote the manuscript. All authors read and edited the manuscript.

## Data availability statement

The datasets generated during and analyzed in the current study are available from the corresponding author upon reasonable request.

## Competing Interests Statement

The authors declare no competing interests.

## Notes

### Competing Interest Statement

The authors have declared no competing interest.

